# Endpoint change is not time-averaged change: a sensitivity analysis of published gill morphology in blunt snout bream

**DOI:** 10.64898/2026.12.28.777065

**Authors:** Ziqi Lin, Jie Chen

## Abstract

Sparse observations can support conflicting descriptions of change over time. This technical note reanalyses 30 digitised group-level bar heights for interlamellar cell mass (ILCM) volume and water-blood barrier (WBB) distance in blunt snout bream (*Megalobrama amblycephala*) from a published study [1]. The values are indexed by plot position and day rather than assigned salinity. For the middle ILCM plot, the final reading was 16.29% above the initial value, but the seven-day time-weighted mean was 7.36% below it under linear interpolation. Holding each interval at its upper endpoint for 80% of its duration, with the remainder used for linear transition, reversed the direction (+1.30%). In a baseline-anchored two-term log model, the day-5 prediction is bounded above by 2.173 even allowing ±0.06 digitisation perturbations and sum of squared log residuals ≤ 10^−12^ at days 1 and 3; the lowest admissible day-5 reading is 2.89 (units of 10^4^ μm^3^). The results identify a conditional limitation of endpoint summaries and of this model family, not a novel salinity mechanism. No new animal or cell experiments were conducted.

## 1. Motivation

Gill morphology matters for gas exchange and osmoregulation, but a morphological proxy is not a direct measure of physiological flux [2,3]. Where a response falls then rises between the initial and final sampling dates, the final measurement alone does not quantify duration or cumulative change. This study illustrates this general problem and tests a particular extrapolation model on published group summaries. It does not estimate treatment effects.

## 2. Data and methods

The supplied BreamGill 3.5 research materials contain six series of five digitised bar heights from Li et al. [1], Fig. 6d (ILCM, 10^4^ μm^3^) and Fig. 6e (WBB, μm), on days 0, 1, 3, 5 and 7. The research materials record the following extraction method: on each linear zero-based axis, y = M(B − P)/(B − T), with reference tick value M, zero-line pixel B, tick pixel T and bar-top pixel P. Values were rounded to two decimals. The specified sensitivity half-widths are deterministic perturbations, not standard errors or confidence intervals. No independent re-digitisation of the source figure is reported here.

The six series are indexed by panel and left/middle/right plot position. The mapping to salinity treatments, individual fish, replicate tanks, and concurrent control time series is not established from the digitised table. The 30 bars are group-level summaries from a single study, not 30 independent fish or tanks. No inferential tests or synthetic observations were used in this analysis.

For observations y_i_ at dates t_i_ and duration T = 7 d, endpoint change E = 100(y_4_/y_0_ − 1); mean change W = 100[I/(Ty_0_) − 1]. Under piecewise linear interpolation, I = ∑ Δt_i_(y_i_ + y_i+1_)/2. Under continuous paths confined to their adjacent endpoint ranges, the infimum L and supremum U of I are obtained by summing Δt_i_ times the lower or higher endpoint. The boundaries are limits; continuity generally prevents attaining them. A constructive alternative uses 80% of each interval at its higher endpoint and the remaining 20% for linear transition, with endpoints fixed; its integral is 0.2I + 0.8U. This is a sensitivity scenario, not an observed physiological path.

For the middle ILCM series, the response model is ln[Y(t)/b] = −a h(t/τ) + c r(t/τ), where h(x) = x exp(1−x), r(x) = 1−(1+x)exp(−x), τ > 0, and b equals the baseline. The model is tested using the day-1 and day-3 readings; day 5 is a retrospective withheld target. This is not independent prospective validation. The analytic bound below deliberately admits unrestricted a and c, extending the original constrained model.

## 3. Results

**Table 1.** Endpoint and time-average contrasts from the digitised table.

| Metric | Plot | End change (%) | Linear mean (%) | Path infimum (%) | Path supremum (%) |
|---|---|---|---|---|---|
| ILCM | Left | +4.72 | −24.55 | −39.32 | −9.77 |
| ILCM | Middle | +16.29 | −7.36 | −18.18 | +3.46 |
| ILCM | Right | −15.15 | −29.54 | −36.96 | −22.11 |
| WBB | Left | −17.33 | −41.75 | −53.78 | −29.71 |
| WBB | Middle | +4.00 | −19.95 | −30.00 | −9.90 |
| WBB | Right | −29.07 | −38.99 | −45.50 | −32.47 |

The middle ILCM series (2.64, 2.22, 1.75, 2.95, 3.07) has a weekly linear mean below baseline and an endpoint above baseline. The 80% upper-endpoint hold produces +1.30%. Under independent reading perturbations ±0.06, the linear mean contrast ranges from −11.32% to −3.21%; this range captures specified digitisation error only and does not include biological variation.

**Figure 1.**
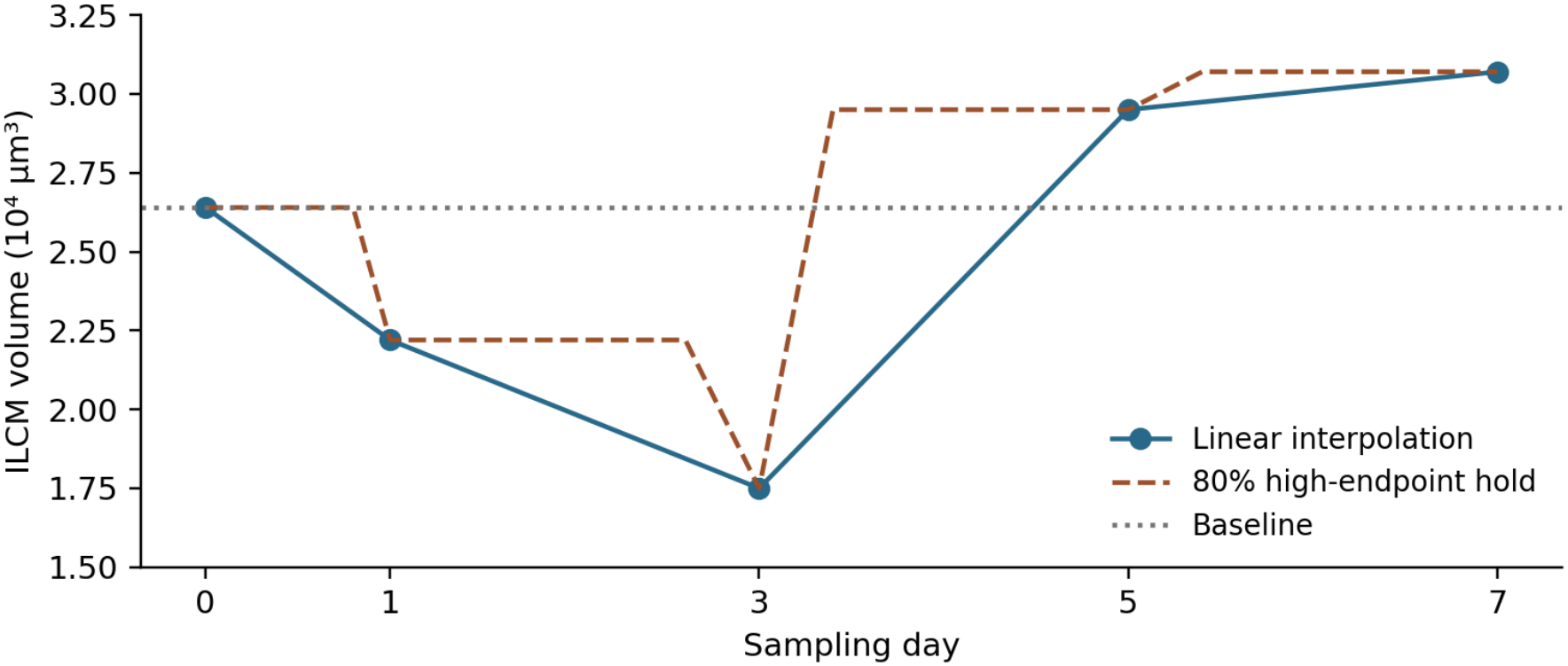
Two continuous paths with the same digitised values. Original replot from estimates of Li et al. [1], Fig. 6d, middle column; not an original figure from the source publication.

### A conditional model bound

Let p = exp(−1/τ), 0 < p < 1. With v_t_ = ln[Y(t)/b], the model becomes v_t_ = c(1−p^t^) + Bt p^t^, where B = −(ea+c)/τ. Eliminate c and B using t=1 and 3 to obtain v_5_ = K v_3_ − A v_1_, with

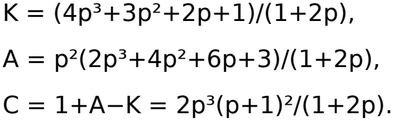

For fixed p, exact interpolation predicts Y(5) = z_0_^C × z_1_^(−A) × z_3_^K, where C is distinct from the model coefficient c. All three weights A,K,C are nonnegative. Within the ±0.06 reading ranges the largest prediction is obtained at z_0_=2.70, z_1_=2.16 and z_3_=1.81. A and K increase with p, with A≤5 and K≤10/3. In fact K′=2p(8p^2^+9p+3)/(2p+1)^2^ and A′=(p^2^+p+1)K′. Therefore, the derivative of the log of this upper envelope has the sign of (p^2^+p+1)ln(z_0_/z_1_)+ln(z_3_/z_0_), a strictly increasing function of p. Any interior stationary point is a minimum, and the supremum lies at an endpoint (p→0 or p→1).

The two limiting predictions are 1.81 and 2.172517. If the sum of squared log residuals on days 1 and 3 is ≤10^−12^, each residual has magnitude ≤10^−6^. The upper envelope can increase by at most exp[(5+10/3)×10^−6^]. Hence Y(5) ≤ 2.17253518 < 2.173. The day-5 reading interval starts at 2.89. The gap excludes this model family under the stated training tolerance, baseline anchor, sampling times and perturbation interval. It is not a confidence bound or a claim that more flexible models fail.

## 4. Limitations and implications

The sign reversal concerns an interpolation-dependent average of published group summaries, not a measured response of an individual or a causal treatment effect. The model test is conditional and retrospective. No dose-specific inference, significance test, biological replication or validated cell-level mechanism follows from these results. The independently recomputed numeric results do not establish accuracy of the original digitisation. Future work could verify bar readings and treatment labels against the original publication, retrieve tank-specific data and concurrent controls, add measurements around days 3–5, and validate predictions in an independent experiment. Such data are not supplied here.

## Supporting information

Supplemental Table 1 - Digitised group bar estimates

Supplemental Table 2 - Recomputed contrasts

Supplemental Code - Python source; save as reproduce.py

## 5. Data, code and declarations

The companion readings.csv contains derived group-level estimates with their source metadata. reproduce.py regenerates summary.csv and checks the stated mathematical bound. Neither source-paper images nor third-party photographs are reproduced. The original experimental data remain with the original investigators. The authors confirm permission to release this manuscript and the accompanying derived data.

## Author contributions

Ziqi Lin carried out hands-on work on the analysis workflow, discussed and refined methods and results with AI assistance, and iteratively revised the research project and manuscript. Jie Chen supervised the research project and serves as corresponding author. Both authors reviewed and approved the manuscript for submission.

## AI assistance

Generative AI tools, including OpenAI ChatGPT in the preparation of this note, were used to assist with research discussion, computational analysis and code, visualisation, manuscript drafting, and iterative revision. Complete model-version records for the underlying workflow are unavailable. AI tools are not authors. The human authors are responsible for the accuracy and interpretation of the work.

## Ethics

No new animal experiments are reported; the original investigators’ ethics approvals should not be attributed to this secondary analysis.

