## Supplemental Code - Python source; save as reproduce.py for "Endpoint change is not time-averaged change: a sensitivity analysis of published gill morphology in blunt snout bream"

"""Recompute deterministic sensitivity results from the supplied digitised bars.
No original images, individual fish observations, or synthetic measurements.
Run with Python 3.10+: python reproduce.py
"""
import csv, math, itertools
from pathlib import Path
root = Path(__file__).resolve().parent
time = [0,1,3,5,7]
with (root/'readings.csv').open(encoding='utf-8-sig',newline='') as f:
    rows=list(csv.DictReader(f))
assert len(rows)==30 and all(r['salinity_assignment']=='unassigned' and r['granularity']=='published group bar' for r in rows)
series={}
for r in rows:
    key=(r['metric'], r['plot'])
    series.setdefault(key,[]).append((int(r['day']),float(r['readout']),float(r['sensitivity_halfwidth'])))
def stats(ys):
    dt=[b-a for a,b in zip(time,time[1:])]
    I=sum(d*(a+b)/2 for d,a,b in zip(dt,ys,ys[1:]))
    U=sum(d*max(a,b) for d,a,b in zip(dt,ys,ys[1:]))
    L=sum(d*min(a,b) for d,a,b in zip(dt,ys,ys[1:]))
    scale=lambda I:100*(I/(7*ys[0])-1)
    return 100*(ys[-1]/ys[0]-1),scale(I),scale(L),scale(U),scale(.2*I+.8*U)
results=[]
for key, obs in series.items():
    obs.sort()
    assert [r[0] for r in obs]==time
    ys=[r[1] for r in obs]; us=[r[2] for r in obs]
    E,W,L,U,H=stats(ys)
    extremes=[stats([v+s*u for v,u,s in zip(ys,us,signs)])[1] for signs in itertools.product([-1,1],repeat=5)]
    results.append([*key,E,W,L,U,H,min(extremes),max(extremes)])
    print(key,*(f'{v:.6f}' for v in results[-1][2:]))
with (root/'summary.csv').open('w',newline='',encoding='utf8') as f:
    w=csv.writer(f);w.writerow(['metric','plot','day7_change_pct','linear_mean_change_pct','bounded_path_infimum_pct','bounded_path_supremum_pct','high_hold_80pct_mean_change_pct','linear_mean_reading_sensitivity_min_pct','linear_mean_reading_sensitivity_max_pct']);w.writerows(results)
m=next(x for x in results if x[:2]==['ILCM','middle'])
assert abs(m[2]-16.2878787879)<1e-6 and abs(m[3]+7.3593073593)<1e-6 and abs(m[6]-1.2987012987)<1e-6
# All-p analytical bound: v5=-A*v1+K*v3; z5 = z0**(1+A-K)*z1**(-A)*z3**K.
def coeff(p):
    k=(4*p**3+3*p*p+2*p+1)/(2*p+1)
    a=p*p*(2*p**3+4*p*p+6*p+3)/(2*p+1)
    c=2*p**3*(p+1)**2/(2*p+1)
    return a,k,c
# The maximum of the envelope is at an endpoint:
# A'/K'=p^2+p+1; log-envelope derivative divided by K' is
# (p^2+p+1)*ln(z0/z1)+ln(z3/z0), strictly increasing with p.
z0,z1,z3=2.70,2.16,1.81
endpoint_values=[z3,z0**(8/3)*z1**(-5)*z3**(10/3)]
bound=max(endpoint_values)*math.exp((5+10/3)*1e-6)
print('analytic upper bound including residual tolerance: ',bound)
assert bound<2.173 and bound<2.89
# Independent numerical spot check of envelope and tolerance (not the proof).
for i in range(10001):
    p=i/10000
    a,k,c=coeff(p)
    v=z0**c*z1**(-a)*z3**k*math.exp((a+k)*1e-6)
    assert v<=bound+1e-12
print('PASS: 30 readings; six calculations; conditional bound; 10,001 envelope checks')
